# Amplitude-Modulated AC Stimulation Enhances Entrainment at the Envelope Frequency in Cerebellar Nuclear and Motor Thalamic Neurons

**DOI:** 10.64898/2026.11.30.770176

**Authors:** Qi Kang, Amir Roshani Talesh, Eric J Lang, Mesut Sahin

**Affiliations:** New Jersey Institute of Technology; New York University, Grossman School of Medicine

**Keywords:** non-invasive brain stimulation, tACS, cerebellar modulation, temporal interference

## Abstract

Amplitude-modulated (AM) transcranial alternating current stimulation (AM-tACS) has raised interest as a neuromodulation tool because of its technical advantages. AM waveforms may induce neural oscillations at their low-frequency envelope while the stimulation current actually switches directions at the higher carrier-frequency and thus substantially reduces the charge-injection requirement from the electrodes. Here, we tested whether AM stimulation of the cerebellar cortex produces stronger low-frequency modulation of downstream sites than constant-amplitude sinusoidal AC stimulation. Extracellular recordings were obtained from the cerebellar nuclear (CN) and motor thalamic neurons during cerebellar cortical stimulation using conventional AC stimulation and AM stimulation with 100 Hz, 200 Hz, or 400 Hz carrier frequencies and envelope frequencies of 2–20 Hz. Entrainment was quantified using the phase-locking value (PLV). During AM stimulation, CN neurons exhibited stronger envelope-frequency modulation at 8 and 20 Hz than AC stimulation, with the strongest effects generally observed using the 200 Hz carrier. The results suggest a mechanism by which the spiking activity of a CN cell can follow the envelope of the AM stimulation waveform through graded synchronization of Purkinje cell (PC) inhibitory inputs converging onto the CN cell. Similar AM-induced enhancement was observed in motor thalamic neurons, suggesting propagation of modulated cerebellar output through the cerebello-thalamic pathway. Also, AM enhancement depended on response modality: neurons with bimodal spike histograms at the carrier frequency showed larger AM-driven increases in modulation than unimodal neurons. When responses were combined across independently recorded neurons as an approximation to population activity, opposing response phases substantially reduced the net modulation during AC stimulation. In contrast, AM responses remained aligned to the envelope cycle, preserving a much stronger low-frequency modulation at the network level. These findings can help design AM-tACS protocols that may improve clinical benefits from cerebellar stimulation and may generalize to other brain sites with similar neural circuitry.

## 2. Introduction

Transcranial alternating-current stimulation (tACS) can modulate neural activity by applying weak sinusoidal electric fields to interact with endogenous rhythms or alter spike timings [1-5]. Animal studies have shown that even extracellular electric fields much weaker than those capable of evoking spiking activity can entrain the endogenous neural activity [2, 4, 6-8]. These effects are important because the functional impact of a neuromodulation paradigm may be induced not only by changing the mean firing rate of neurons, but also by systematically shifting the times of individual spikes, the primary mechanism utilized by tACS [2, 4, 9]. Therefore, understanding how the stimulation frequency, amplitude, and temporal structure shape spike timings is essential for designing stimulation paradigms that can effectively modulate neural circuits. Most transcranial stimulation studies focus on cortical targets because the electric field decreases strongly with depth [10-16], making direct stimulation of subcortical structures difficult without exposing superficial tissue to higher field strengths. Furthermore, substantial attenuation of externally applied currents by the scalp and skull can limit the electric-field strength reaching the brain [17]. Purkinje cell axons are the sole output of the cerebellar cortex and they exert a powerful GABAergic inhibition over cells of the cerebellar nuclei (CN) [18, 19]. The CN, in turn, provide a major input to the thalamus and other subcortical structures [20]. Thus, stimulation of the cerebellar cortex has the potential to influence not only the local cerebellar activity but also the activity in the motor and non-motor circuits of the cerebrum.

The cerebellum is an attractive target for non-invasive neuromodulation because it is involved in motor coordination and learning, and cerebellar pathology is implicated in motor disorders such as essential tremor [21, 22], dystonia [23], and even Parkinson’s disease [24, 25]. Cerebellar stimulation has been explored in human studies using both direct-current [26-31] and alternating-current paradigms [31-39], with effects reported on motor learning, corticospinal excitability, and cerebello-cortical connectivity. Several cerebellar tACS (ctACS) studies particularly looked at the stimulation frequency as a factor and the aftereffects of the stimulation and reported contradictory results [40, 41]. Thus, the cellular and circuit mechanisms underlying ctACS remain incompletely understood because single cell data under AC fields is scarce. The cerebellum is an ideal brain site to study the effects of tACS because it has a highly ordered architecture stereotypically repeated across the cerebellar cortex and well-defined orientation of the PCs, which are the cells primarily affected by the exogenous electric fields with their large planar dendritic trees [42, 43].

Previous animal studies from our laboratories demonstrated that cerebellar AC stimulation can entrain the simple-spike activity of PCs and that the phase of entrainment depends on the direction of the applied electric field relative to cerebellar cortex [43]. Subsequent work showed that AC stimulation of the cerebellar cortex can entrain CN neurons trans-synaptically through PC axons and that the modulation is frequency dependent, with midrange frequencies around 100 Hz producing stronger entrainment than other frequencies [10, 44-46]. More recently, we demonstrated that cerebellar tACS can also modulate cells in the motor thalamus and that thalamic entrainment peaks around similar frequencies as the CN cells [47]. These studies established that AC entrainment of the PCs at millisecond time frames can propagate through the cerebello-thalamic pathway, involving both inhibitory and excitatory synapses. On the other hand, they also revealed that a key limitation of conventional low-frequency AC stimulation is its relative ineffectiveness at producing strong low-frequency modulation in CN and thalamic neurons [44, 45, 47]. This limitation is important because many ctACS paradigms are designed to target low-frequency brain oscillations that are often associated with motor control, tremor, and large-scale coordination of neural activity [35-37, 48, 49].

AM sinusoidal waveforms have garnered interest in tACS [50, 51] and temporal-interference (TI) stimulation [52-56] where high-frequency carrier signals are used to induce modulation at the low-frequency envelope and may overcome technical limitations of conventional low-frequency stimulation. Computational work suggested that AM-tACS could produce neuromodulation at the envelope frequency, yet higher amplitudes are required than standard low-frequency AC stimulation [50]. Some studies suggest that the effects of AM stimulation may depend primarily on the carrier frequency rather than direct neuronal tracking of the envelope [51, 57]. The circuit mechanisms by which AM waveforms produce envelope-frequency modulation remain debated.

Here, we tested whether AM stimulation of the cerebellar cortex produces stronger low-frequency modulation in downstream cerebellar output pathways than conventional AC stimulation. We recorded from CN and motor thalamic neurons during AM and conventional AC stimulation. Responses of CN neurons to abrupt waveform transitions were also examined to provide insight into the possible mechanism of AM-induced entrainment.

## 3. Methodology

### 3.1. General Experimental Procedures

Motor thalamus and cerebellar experiments were performed in a total of 15 adult male Sprague-Dawley rats (200–350 g, Charles River Laboratories). All experimental procedures were approved by the Institutional Animal Care and Use Committee (IACUC) at Rutgers University-Newark and were conducted in accordance with the National Institutes of Health Guide for the Care and Use of Laboratory Animals. All experiments were performed with the animals secured in a stereotaxic frame inside a Faraday cage. Body temperature was continuously monitored using a rectal probe and maintained with a feedback-controlled heating pad. Blood oxygen saturation was maintained above 90% using a pulse oximeter attached to the hind paw throughout the experiment. The anesthesia regimen, the electrodes used for stimulation and spike recording, and the spike detection and sorting procedures were different for the CN and thalamic cells, which were also collected in separate sets of animals, and thus described below separately.

### 3.2. Spike Recording in Cerebellum

#### 3.2.1. Surgical preparation

Animals were initially anesthetized with 5% isoflurane in an induction chamber and subsequently transferred to a stereotaxic frame inside a Faraday cage. During surgery and data collection, anesthesia was maintained with a ketamine/xylazine mixture (80 mg/kg ketamine and 8 mg/kg xylazine, intraperitoneal). Supplemental ketamine (15 mg/kg, intraperitoneal) was administered as needed based on the pedal withdrawal reflex. Following exposure of the posterior skull, a craniotomy was performed over the cerebellum. The dura was carefully preserved throughout the experiment, and electrical stimulation was delivered directly to its surface.

#### 3.2.2. Electrical stimulation

Electrical stimulation was delivered through a custom flexible printed circuit board (flex-PCB) electrode placed on the exposed dura over the cerebellar para vermal area in crus II. The stimulating electrode consisted of sixteen planar contacts arranged on a circular ring. For the experiments presented in this study, four adjacent contacts on opposite sides of the ring were electrically connected to form a symmetric bipolar stimulation configuration, producing an electric field oriented along the rostrocaudal axis. Stimulus waveforms were generated in MATLAB (MathWorks, Natick, MA) and delivered through a PCI-6255 data acquisition board (National Instruments, Austin, TX) and a constant-current stimulus isolator (Model 1208HV, Caputron, Hillsborough, NJ). Conventional alternating-current (AC) stimulation, amplitude-modulated (AM) stimulation, and square-wave stimulation were delivered using the experimental setup illustrated in Fig. 1. AM stimulation was generated by multiplying a sinusoidal carrier at frequency (f_c_) by a sinusoidal modulation signal with a frequency of f_e_ /2, where f_e_ is the envelope frequency. PLV during AM stimulation was calculated with respect to the envelope cycle (1/f_e_). The odd and even cycles of AM envelope started either with the same or opposite phases of the carrier signal depending on fc/fe ratio (see Supplementary Fig. 1 for explanation).

**Fig. 1.**
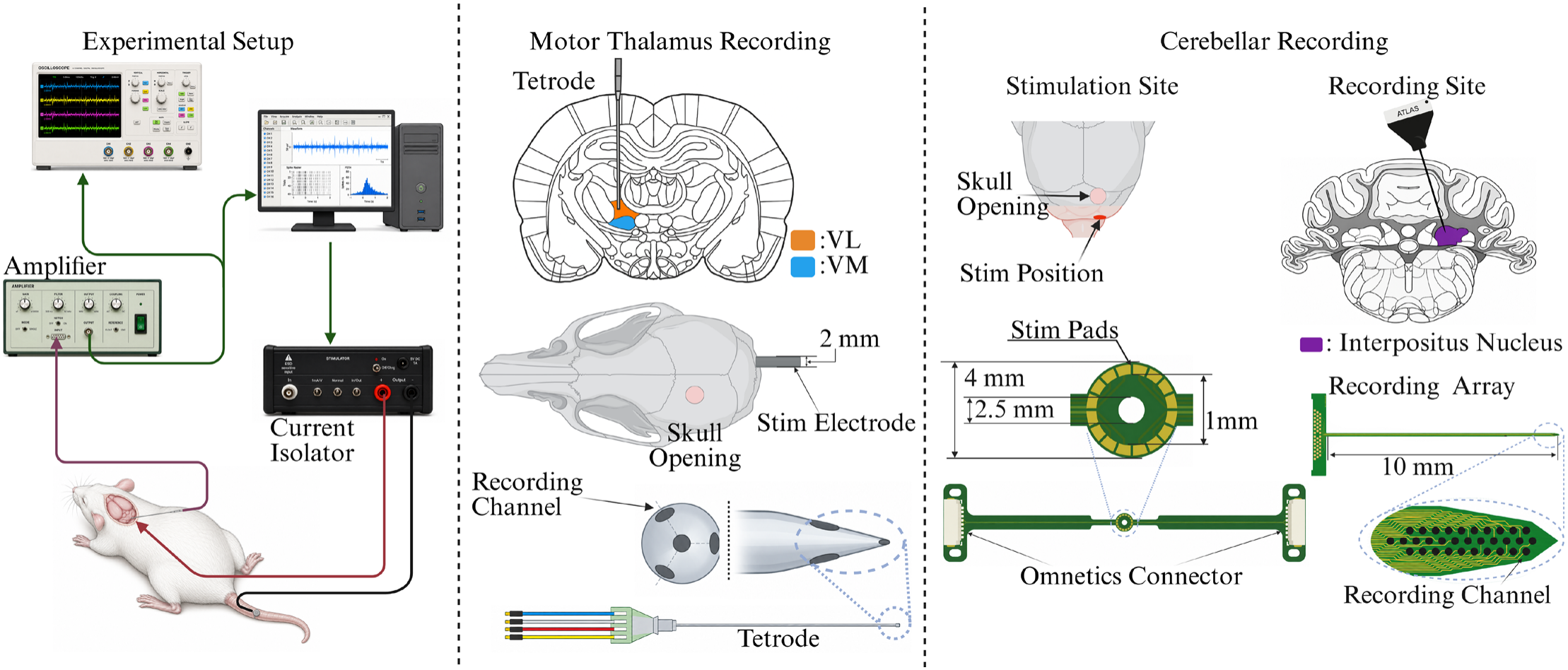
Experimental setup. *Left:* Schematic of the experimental setup for motor thalamus and cerebellar recordings. Only one recording configuration was used in each animal. ***Middle:*** Experimental configuration for motor thalamus recordings. The schematic shows a coronal brain section (from Figure 58 in Paxinos and Watson [58]) indicating the recording location in the motor thalamus; a dorsal view of the skull illustrating the craniotomy and stimulation electrode placement; and the tetrode with an enlarged view of its tip showing the recording contacts. ***Right:*** Experimental configuration for cerebellar recordings. The schematic shows the skull opening for recording electrode and the stimulation electrode placement over cerebellum; a coronal brain section indicating the recording location in the interpositus nucleus; and the custom-designed stimulation electrode design consisting of 16 contacts arranged around a central opening. The layout of the 32-channel Atlas electrode contacts is also shown.

#### 3.2.3. Data acquisition

Extracellular recordings were obtained from CN neurons using a 32-channel silicon probe (E32Tri+R-S1, Atlas Neuroengineering). For CN recordings, the probe was positioned to target the interpositus nucleus (AP= −11.59 ± 0.27 mm and ML= 0.56 ± 0.47 mm). The probe was inserted at a 20° lateral angle and advanced 5.08 ± 0.45 mm from the dural surface, as measured along the insertion trajectory using a digital micrometer. Neural activity was acquired using an RHD Recording System (Intan Technologies, Los Angeles, CA) and stored for offline analysis. Two analog input channels of the Intan recording system were dedicated to synchronizing stimulation with neural recordings. A single 60-s trial was acquired at each recording position for each stimulation condition. After completing a full set of trials, the recording probe was advanced to a new position. A total of 108 CN neurons were recorded from 7 animals with the mean stimulation amplitude of 49±22 µA across the neurons both for AC and AM waveforms.

#### 3.2.4. Spike sorting

For each recording trial, stimulation artifacts were estimated using a moving average computed over 40 consecutive stimulation cycles and subtracted from the raw recordings (Fig. 2). The artifact-free signals were subsequently band-pass filtered between 100 Hz and 10 kHz in MATLAB. Signals obtained at a given recording position during both AM and AC stimulation were concatenated into a single continuous recording prior to spike sorting. Spike sorting was performed using *Kilosort4* through the *SpikeInterface* framework. *Kilosort4* was run primarily using default parameter values, with the following settings used for most recordings: sampling frequency = 25 kHz, highpass_cutoff = 300 Hz, batch_size = 75,000 samples, dminx = 25 µm, and max_channel_distance = 40 µm. Following automated spike sorting, the identified clusters were imported back into MATLAB for manual curation.

**Fig. 2.**
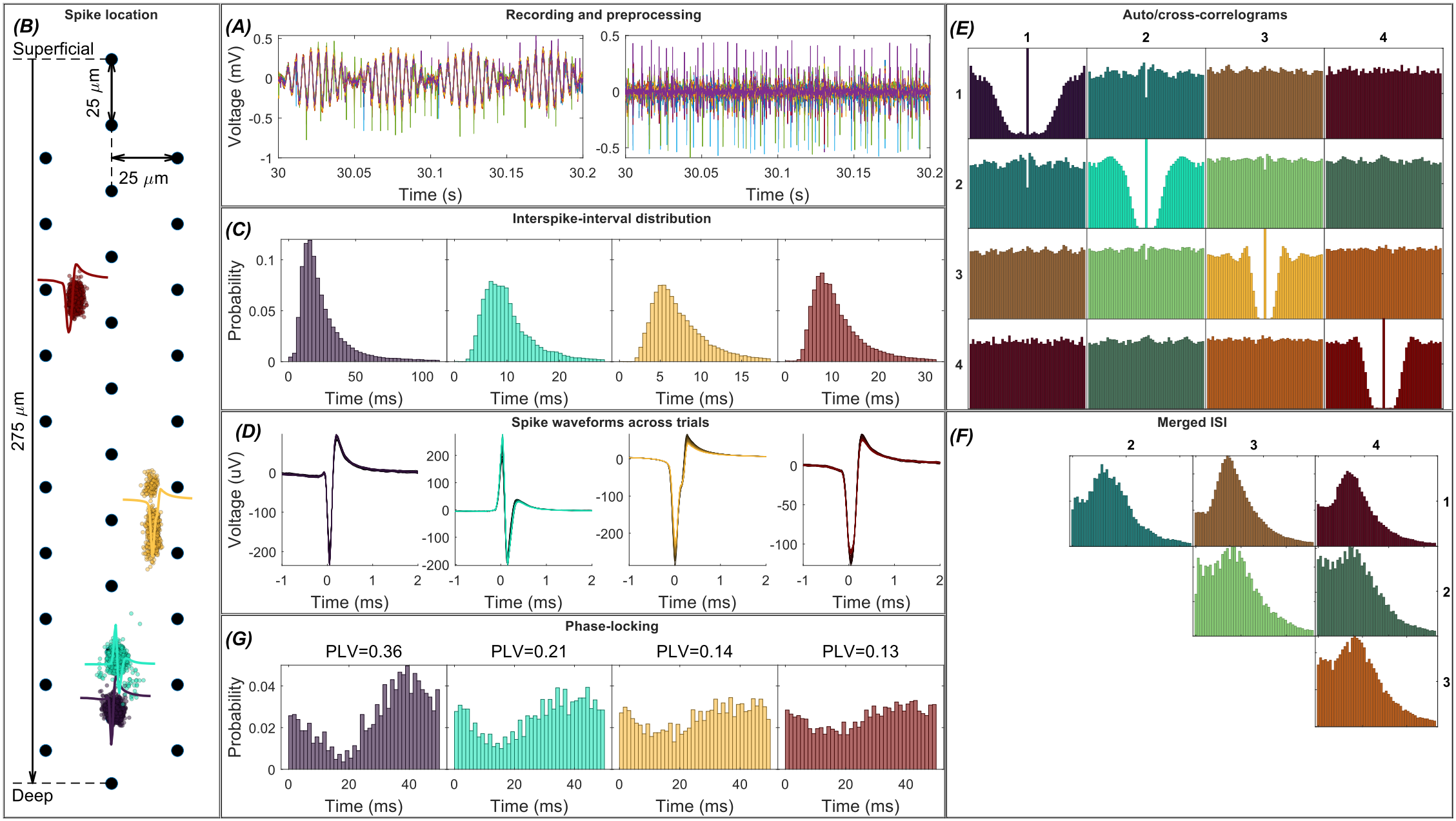
Spike-sorting workflow in the order of progressing from A through G during AM stimulation. Representative examples illustrating the preprocessing, spike sorting, and manual curation procedures used for cerebellar recordings for 36 consecutive trials. ***(A)*** Representative extracellular **recordings** from 32 channels before (left) and after (right) stimulation-artifact removal and filtering (shown for four cycles of AM200-20 stimulation). ***(B)*** Estimated locations of the individual spikes for each unit on the recording probe by *Kilosort4*. The displayed waveform for each unit is the average spike waveform from the recording channel with the largest amplitude. ***(C)*** ISI distributions of the identified units used to assess refractory-period violations. ***(D)*** Average spike waveforms calculated separately for each recording trial and superimposed to demonstrate waveform consistency throughout the recording session. ***(E)*** Auto-correlograms (diagonal) and cross-correlograms (off-diagonal). The central bins of the auto-correlograms were truncated for visualization. ***(F)*** Merged ISI distributions for each pair of units examined during manual cluster curation, used together with waveform and correlation analyses to evaluate whether clusters represented distinct units or should be merged. ***(G)*** Probability histograms of the units relative to the AM stimulation envelope, with the corresponding PLVs indicated above each histogram (obtained during AM200-20 stimulation).

Only well-isolated single units with stable spike waveforms throughout the recording session were retained for further analysis. Cluster quality was evaluated by examining waveform morphology and consistency across trials, firing characteristics, interspike-interval (ISI) histograms, and ISI return maps (Fig. 2). Autocorrelograms were also inspected for refractory-period violations and to assess single-unit isolation, whereas cross-correlograms and merged ISI distributions between clusters were used to identify potential duplicate units. Clusters exhibiting unstable firing, waveform drift, refractory-period violations, or contamination from neighboring units were excluded. These measures were considered jointly during manual curation rather than applying a fixed numerical threshold to any individual measure. For these datasets, 271 clusters were initially labeled as “good” by *Kilosort4*, of which 108 units (∼40%) were retained following manual curation.

For the analysis of response modality based on responses during 100-Hz AC stimulation (Fig. 6) and square wave stimulation (Fig. 3), the complete set of trials at each recording position was concatenated and sorted as a continuous recording to maintain unit identity across stimulation conditions. When *Kilosort4* separated spikes originating from the same neuron into multiple clusters, these clusters were manually merged based on waveform similarity, firing characteristics, and correlation analyses. For this dataset, 353 clusters were initially labeled as “good” by Kilosort4, of which 79 units (∼22%) were retained following manual curation.

**Fig. 3.**
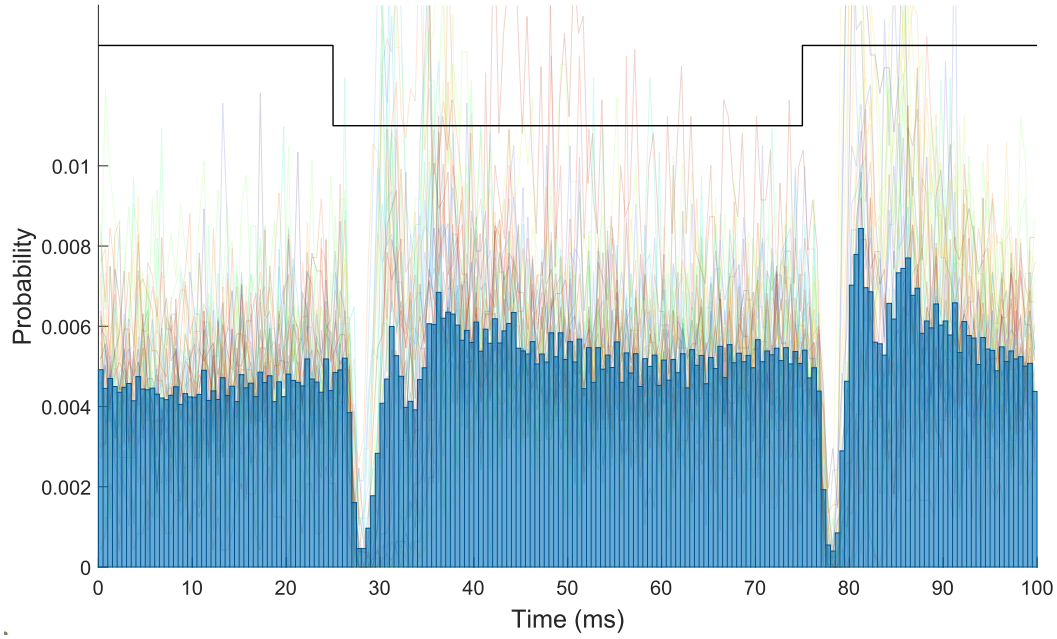
Transition-evoked responses of CN neurons to square-wave stimulation. Spike responses were measured during 10-Hz square-wave stimulation of the cerebellar cortex, with rising and falling waveform transitions occurring at 50-ms intervals. The blue histogram shows the combined spike-probability distribution across all recorded CN neurons (42 neurons from 4 rats). Colored traces show individual neurons. The black trace at the top indicates the timing of the square-wave stimulus waveform.

### 3.3. Spike Recording in Thalamus

#### 3.3.1. Surgical preparation

Animals were initially anesthetized with 5% isoflurane in an induction chamber and transferred to a stereotaxic frame inside a Faraday cage. During surgery and data collection, anesthesia was maintained with urethane (1.35 g/kg, intraperitoneal). Supplemental urethane (0.25 g/kg, intraperitoneal) was administered as needed based on the pedal withdrawal reflex. The skin over the skull was removed to expose the cranial surface. A 1.5 mm craniotomy was made above the ventral motor thalamus for insertion of the recording electrode.

#### 3.3.2. Electrical stimulation

Stimulus waveforms were generated using the same setup described in Spike Recording in Cerebellum section above and delivered transcranially without opening the skull over the cerebellum through a 2-mm diameter Ag/AgCl disk electrode positioned over the right paravermal Crus II region contralateral to the recording site (Fig. 1). Conductive gel was applied between the electrode and skull to ensure stable electrical contact. A disposable ECG electrode attached to the tail served as the return electrode.

#### 3.3.3. Data acquisition

Extracellular recordings were obtained using tetrodes (1–2 MΩ, Thomas Recording Scientific Resources, Germany). Neural signals were amplified (Model 1700, A-M Systems), band-pass filtered between 100 Hz and 10 kHz, digitized at 100 kHz, and stored for offline analysis (Fig. 1). A total of 30 neurons were recorded from 8 animals. Each recording consisted of multiple trials lasting 60–120 s. Stimulation amplitude was adjusted to produce reliable spike modulation and had a mean of 205±37 µA across neurons for both AC and AM stimulation. Additional experimental details were reported previously [47].

#### 3.3.4. Spike sorting

Spike sorting for the thalamic recordings followed the procedure described in our previous study [47]. Briefly, stimulation artifacts were removed using a moving stimulus-triggered average computed over a sliding window of 40 stimulation cycles. The signals were subsequently band-pass filtered between 100 Hz and 10 kHz. Candidate spikes were detected by thresholding and clustered using principal component analysis followed by Gaussian mixture model. To maintain unit identity across trials, the cluster parameters obtained from the model were retained and applied to subsequent trials. Cluster stability was verified by examining waveform consistency, principal component distributions, spike amplitudes, and inter-spike interval (ISI) histograms throughout the recording session.

### 3.4. Phase-Locking Analysis

For standard AC stimulation, spike phases were referenced to the AC cycle, whereas for AM stimulation they were referenced to the envelope cycle. The mean phase vector (MPV) was computed as MPV = mean(*e*^*iθ*^), where *θ* represents the phase angle of each spike within the stimulation cycle. The phase-locking value (PLV) [59] was defined as the magnitude of the MPV and was used to quantify the strength of modulation (Fig. 2).

For AC stimulation, the PLV was computed in two different reference frames. PLV1 was calculated with respect to the stimulation frequency, whereas PLV2 was calculated with respect to twice the stimulation frequency. PLV2 was introduced because some neurons exhibited two preferred firing phases (bimodal) separated by approximately 180°, resulting in cancellation of the phase vectors and artificially low PLV1 values. In this study, PLV2 was used only to characterize neuronal response modality during 100-Hz AC stimulation, and all comparisons of modulation strength between AC and AM stimulation were based on PLV1. The statistical significance analysis of PLVs and the thresholds for statistically significant levels of modulation followed the procedure described in our previous study [47].

## 4. Results

### 4.1. Transition-evoked modulation of cerebellar nuclear activity

To investigate how rapid changes in stimulation current influence CN activity, we first examined neuronal responses to the rising and falling transitions of square-wave stimulation. Spike times were aligned to transitions of a 10-Hz square-wave stimulus delivered to the cerebellar cortex and pooled across multiple stimulation cycles (Fig. 3). Individual CN neurons exhibited diverse responses with varying levels of sensitivity to the upward and downward transitions. However, when responses were combined across all recorded neurons, a clear reduction in firing probability was observed immediately following both transitions. The combined response revealed a pronounced suppression of CN activity lasting approximately 5 ms. Firing probability subsequently recovered and gradually returned to its pre-transition baseline after peaking twice. These results indicate that, despite diversity in the responses of individual neurons, both upward and downward waveform transitions produce a brief inhibitory response at the population level in CN neurons. This transition evoked inhibition provides a basis for interpreting the low-frequency modulation observed during AM stimulation in subsequent sections.

### 4.2. AM in CN

To determine whether AM stimulation improves low-frequency modulation of the cerebellar output, responses of CN neurons were examined during constant-amplitude sinusoidal AC stimulation and AM stimulation using carrier frequencies of 100 Hz (AM-100), 200 Hz (AM-200) and 400 Hz (AM-400). Representative responses from a CN neuron are shown at 4-Hz and 20-Hz modulation frequencies for AM-100, AM-200, and conventional AC stimulation in Fig. 4A. AM stimulation produced clear oscillatory changes in spike probability that followed the envelope of the stimulation waveform, whereas responses during AC stimulation exhibited weaker modulation. The difference was particularly apparent at 20 Hz, where both AM stimulations generated pronounced changes in spike probability distribution.

**Fig. 4.**
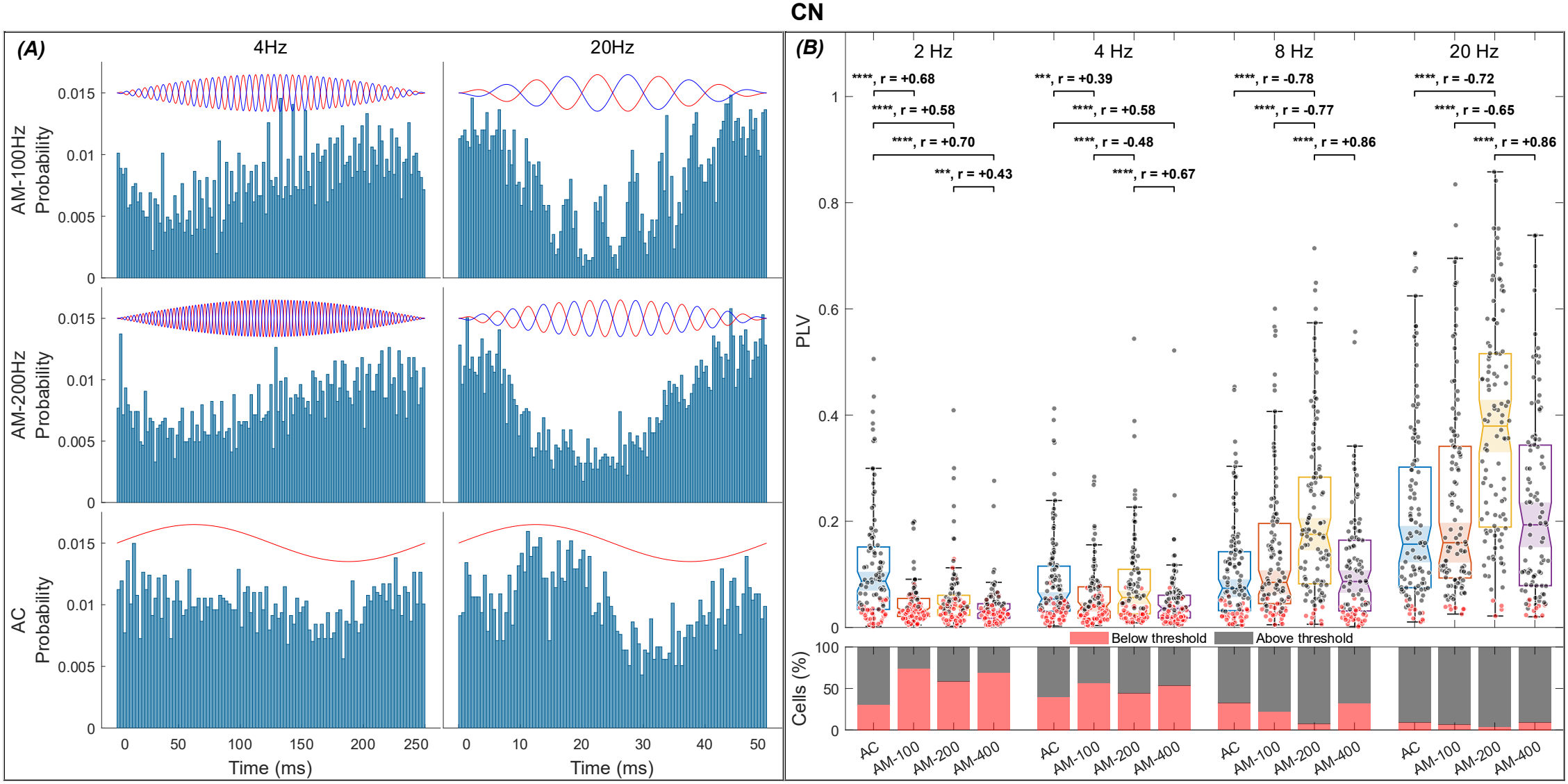
Amplitude modulation produces low-frequency entrainment in cerebellar nuclear neurons. ***(A)*** Representative spike-probability histograms from a CN neuron during stimulation at modulation frequencies of 4 and 20 Hz. Responses are shown for AM stimulation with 100-Hz (AM-100) and 200-Hz (AM-200) carrier frequencies and for conventional AC stimulation. Red and blue traces represent the stimulation waveforms during the positive and negative half-cycles of the modulating sinusoidal signal. Because the modulation signal has opposite polarity in each half-cycle, the AM stimulation waveform in the examples shown exhibit opposite phases during consecutive envelope cycles (e.g. modulating frequency is 2 Hz for the top left panel where f_e_=4 Hz). ***(B)*** PLVs measured across all recorded CN neurons during conventional AC and AM stimulation at (envelope) frequencies of 2, 4, 8, and 20 Hz (108 neurons from 7 rats). Individual neurons are shown as points, with red points indicating PLVs that did not exceed the modulation threshold based on chance, calculated for each frequency. Pairwise comparisons were performed using two-sided Wilcoxon signed-rank tests with Bonferroni correction for multiple comparisons; effect sizes are shown as 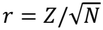 [60], with comparisons performed from left to right such that positive *r*indicates a larger value for the left condition and *vice versa*. (\*\*\**p* < 0.001, \*\*\*\**p* < 0.0001). The stacked bars below show the percentage of neurons with PLVs below (red) or above (gray) the modulation threshold calculated based on chance.

Across all recorded neurons, similar trends were observed (Fig. 4B). In many trials at 2 and 4 Hz, the PLVs remained below the modulation thresholds, despite several statistically significant differences between stimulation paradigms. At 8 and 20 Hz, where a greater proportion of neurons exhibited above-threshold PLVs, AM-200 produced substantially stronger phase locking than the other stimulation conditions. At 8 Hz, AM-200 PLV was greater than AC, AM-100 and AM-400. Similarly, at 20 Hz, AM-200 produced greater PLV than AC, AM-100 and AM-400. In contrast, AM-100 and AM-400 did not differ significantly from conventional AC at either 8 or 20 Hz. These results indicate that amplitude modulation significantly improves low-frequency entrainment of cerebellar nuclear activity at 8 Hz and 20 Hz envelope frequencies, with the strongest and most consistent enhancement observed using the 200-Hz carrier.

An important question is whether the low-frequency modulation observed in CN neurons originates in individual PCs or emerges through the PC–CN connection. To examine this question directly, we recorded PC responses during AM stimulation (Supplementary Fig. 2). The recordings revealed strong carrier-frequency entrainment but comparatively weak envelope-frequency modulation. This result suggests that the pronounced low-frequency modulation in CN neurons is not simply inherited from individual PCs but may emerge through the PC to CN interaction.

### 4.3. AM in Thalamus

To determine whether AM-induced modulation observed in cerebellar output propagates to downstream targets, neuronal responses were recorded from the motor thalamus (TH) (Fig. 5). As in CN neurons, thalamic neurons exhibited clear modulation of spike probabilities during AM stimulation. At 20 Hz, oscillatory changes in firing probabilities were prominent for both carrier frequencies of AM stimulation. In contrast, AC stimulation produced relatively weaker modulation at both frequencies.

**Fig. 5.**
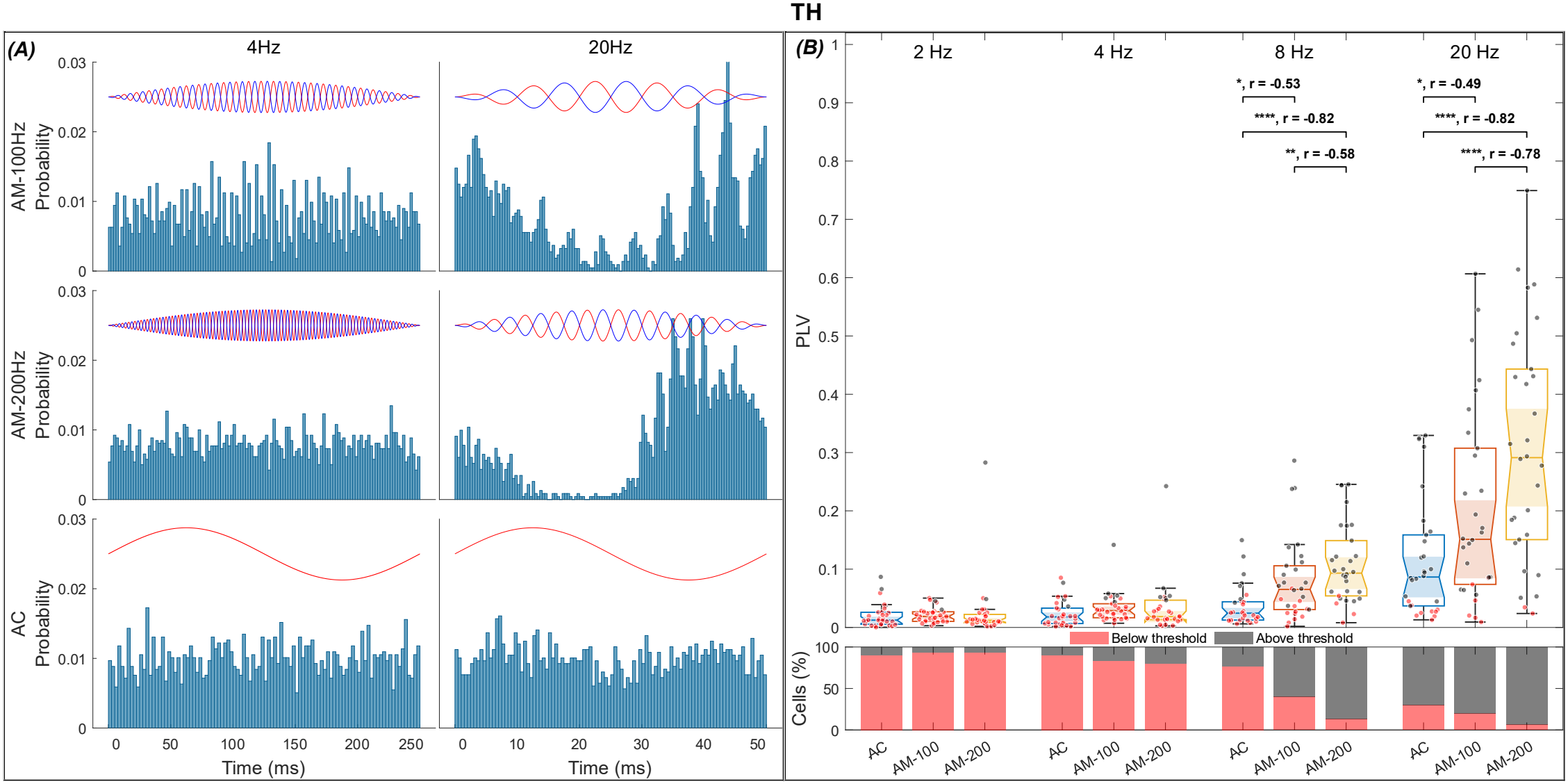
Amplitude modulation produces robust envelope-frequency entrainment in thalamic neurons. ***(A)*** Representative spike-probability histograms from a thalamic neuron. See *Fig. 4A* caption for details. ***(B)*** PLVs measured across recorded thalamic neurons during conventional AC, and AM-100 and AM-200 stimulation at envelope frequencies of 2, 4, 8, and 20 Hz (30 neurons from 8 rats). See *Fig. 4B* caption for details. (\**p* < 0.05, \*\**p* < 0.01, \*\*\**p* < 0.001, \*\*\*\**p* < 0.0001).

Across all recorded neurons, these observations were generally preserved (Fig. 5B). At low frequencies, differences between stimulation conditions were relatively small and were not significant. However, at 8 Hz and 20 Hz, AM-200 produced significantly larger PLVs than both conventional AC and AM-100, while AM-100 also produced significantly larger PLVs than AC. Thus, at these frequencies, the response followed the pattern AM-200 > AM-100 > AC. The preservation of these trends in both CN and thalamic populations suggests that envelope-frequency modulation generated by AM stimulation is effectively transmitted through the cerebello-thalamic pathway.

The comparisons in Fig. 4 and Fig. 5 were based on individual neurons pooled across animals. To determine whether the observed enhancement was consistent within each animal individually, AM-200 was selected as a representative AM carrier frequency, and paired PLV differences between AM-200 and conventional AC stimulation were calculated for individual neurons and averaged within each animal (Supplementary Fig. 3). At 8 Hz, all seven CN animals and all eight thalamic animals exhibited positive mean PLV differences, while at 20 Hz, positive differences were observed in all seven CN animals and seven of eight thalamic animals. These results indicate that the enhanced phase locking during AM-200 stimulation at 8 and 20 Hz was consistent across animals rather than being driven by a subset of animals contributing disproportionately to the results.

### 4.4. Modality of Probability Histograms and AM Stimulation

We next investigated whether the relative effectiveness of AM stimulation depends on response modality. The ratio *PLV2/PLV1* during 100-Hz AC stimulation was used as a continuous index of response modality, with larger values indicating a greater relative contribution of the second-harmonic component. The relative enhancement produced by AM stimulation was quantified as *PLV*(*AM*)*/PLV*(*AC*) (Fig. 6A). For this analysis, 20 Hz was selected as a representative modulation frequency because it generally produced the strongest PLV. The relative effectiveness of AM stimulation increased with *PLV2/PLV1*, producing a significant positive correlation between *log*(*PLV2/PLV1*) and *log*(*PLV*(*AM*)*/PLV*(*AC*)) (*r* = 0.66, *p* = 2.3 ⨯ 10^−11^). Thus, neurons exhibiting greater second-harmonic dominance during 100-Hz AC stimulation tended to show a greater relative advantage of AM-200 over conventional AC stimulation at 20 Hz. When the relationship was examined separately across all carrier and envelope frequency combinations (Supplementary Fig. 4), positive correlations were observed in all 12 conditions where only 6 were statistically significant (p < 0.05). The strongest correlations occurred at 20 Hz for all three carrier frequencies (r = 0.466, 0.665, and 0.551 for AM-100, AM-200, and AM-400, respectively; all p < 0.0001), suggesting that the association between response modality and the relative effectiveness of AM stimulation was not limited to the representative AM200-20 condition.

Although the continuous *PLV2/PLV1* ratio provides a useful measure of response modality, categorizing neurons into groups facilitates comparisons across stimulation conditions and frequencies. Previous studies have shown that CN neurons can exhibit unimodal or bimodal responses to AC stimulation [10, 45, 46]. For the present analysis, neurons with PLV1 > PLV2 during 100-Hz AC stimulation were classified as unimodal, whereas neurons with PLV2 > PLV1 were classified as bimodal. This classification provides a practical separation of the responses but should not be interpreted as a strict boundary between two distinct response types.

To determine whether the increasing relative effectiveness of AM stimulation with greater bimodality reflected changes in AM modulation, AC, or both, PLVs were compared between the unimodal and bimodal groups (Fig. 6B). At 20 Hz, neurons classified as unimodal exhibited significantly greater phase locking during AC stimulation than bimodal neurons (Wilcoxon rank-sum test, *p* < 0.0001, effect size *r* = 0.58). In contrast, no significant difference between the two groups was observed during AM-200 stimulation. The same pattern can be seen in the frequency-response curves (Fig. 6C) where the difference in PLV between unimodal and bimodal neurons is greater during conventional AC stimulation than during AM-200 stimulation. Together, these results suggest that the increasing *PLV*(*AM*)*/PLV*(*AC*) ratio with greater bimodality primarily reflects the reduced effectiveness of conventional AC stimulation in neurons with stronger bimodal characteristics, whereas AM envelope-frequency modulation is comparatively less sensitive to response modality. This pattern was also observed for all the other stimulation conditions and frequencies (Supplementary Fig. 5). During AC stimulation, unimodal neurons exhibited significantly greater PLVs than bimodal neurons at all four tested frequencies (2, 4, 8, and 20 Hz), whereas no significant differences between the groups were observed during AM-100, AM-200, or AM-400 stimulation at any of these frequencies.

**Fig. 6.**
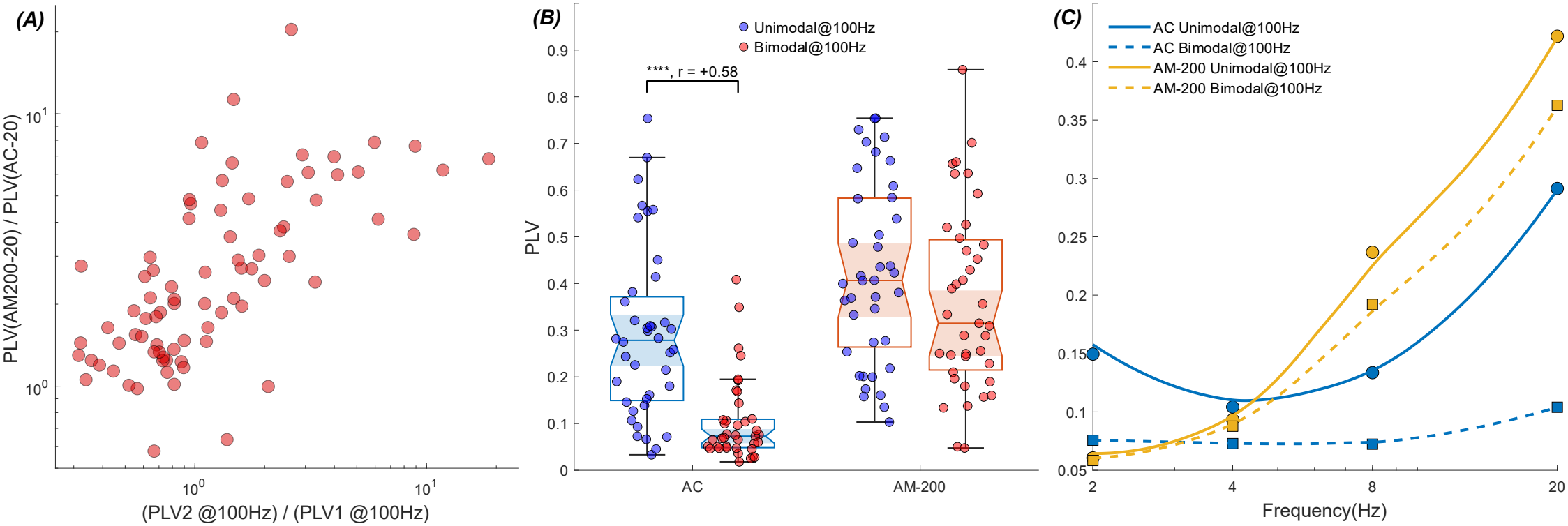
Effect of modality on conventional AC and AM modulation in CN cells (79 neurons in 7 rats). ***(A)*** Relationship between modality, quantified as PLV2/PLV1 during 100 Hz AC stimulation, and the relative enhancement produced by AM stimulation, quantified as *PLV*(*AM*200 − 20)/*PLV*(*AC* − 20). Each point represents one neuron and both axes are displayed on logarithmic scales. ***(B)*** PLVs measured at the stimulation or envelope frequency during AC stimulation, and AM stimulation with carrier frequency of 200 Hz and 20 Hz envelope. Neurons were classified as unimodal (PLV1 > PLV2) or bimodal (PLV2 > PLV1) according to their responses during 100 Hz stimulation. Significant differences between unimodal and bimodal groups are indicated (\*\*\*\**p* < 0.0001, Wilcoxon rank-sum test; effect size 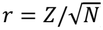. ***(C)*** Mean PLV curves for unimodal and bimodal neurons (as determined @100 Hz AC) during AC and AM-200 stimulation.

### 4.5. Difference in Population responses between AC and AM stimulation

Thus far, modulation has been quantified using the PLVs of individual neurons. However, in a functioning neural circuit, the physiological impact of stimulation depends on the collective activity of the neuronal population rather than on the responses of individual cells. To examine population-level modulation, stimulation-locked histograms were constructed by combining responses from all recorded CN and motor thalamic neurons during AM100-8, AM100-20, AM200-8, AM200-20, AC-8, and AC-20 stimulation (Fig. 7A, B). Unlike PLV, which reduces modulation to a single value, these histograms reveal the temporal dynamics of the population response throughout the stimulation cycle.

**Fig. 7.**
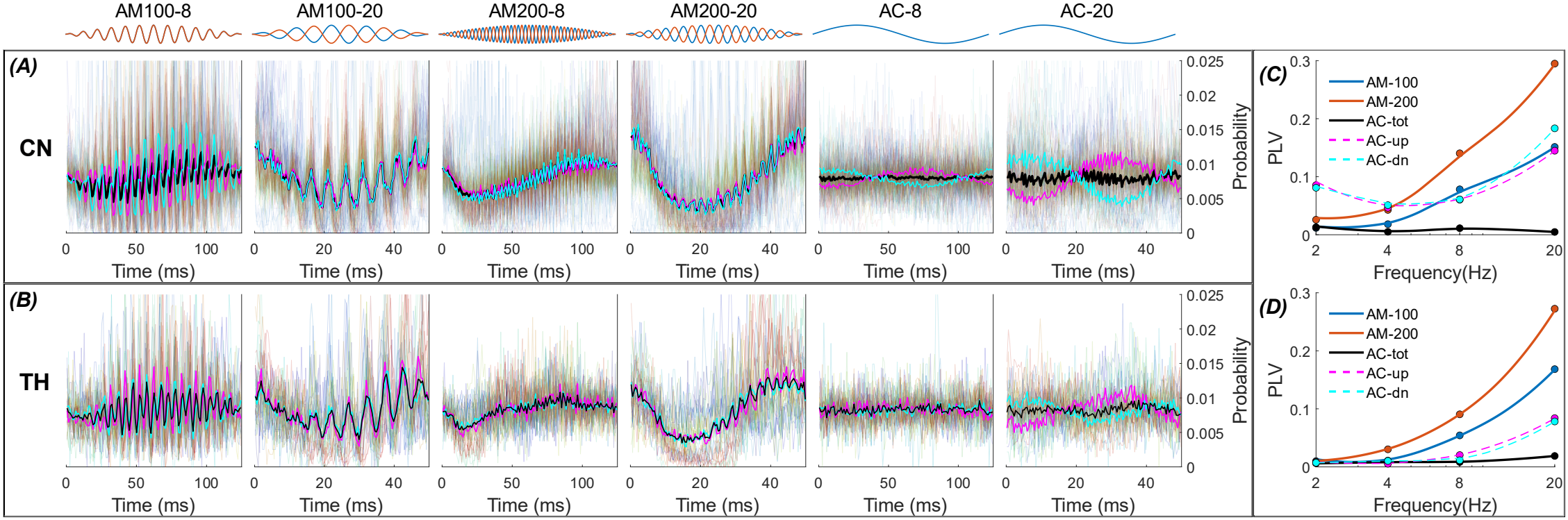
Aggregate population responses in thalamic and CN cells during AM and AC stimulation. ***(A)*** Combined CN cell population responses during AM100-8, AM100-20, AM200-8, AM200-20, AC-8, and AC-20 stimulation. Colored traces represent individual neurons, and the black trace represents the aggregate population response obtained by combining spike locations across all recorded cells. Magenta and cyan traces indicate upward- and downward-responding subpopulations, respectively, classified according to their preferred phase during AC-20 stimulation. ***(B)*** Same analysis as in A for thalamic neurons. ***(C, D)*** PLVs calculated from the combined spike locations of all recorded neurons for CN and thalamic populations, respectively. Solid black lines show the aggregate population response, whereas dashed magenta and cyan lines show upward and downward subpopulations. Because neurons were recorded individually across multiple animals rather than simultaneously, these aggregate responses represent an estimate of population-level modulation obtained by combining stimulation-locked responses across neurons, rather than a direct measurement of simultaneous network activity.

For both CN and thalamic cell populations, AC stimulation produced substantially weaker modulation in the aggregate population response than would be expected from the entrainment observed in individual neurons discussed in previous sections. Inspection of the response phases revealed that the population could be separated into two distinct subgroups with approximately 180° phase difference. Based on their preferred phase during AC-20 stimulation, CN and thalamic neurons were classified as upward- or downward-responding. When analyzed separately, both groups exhibited clear modulation at stimulation frequency. However, because these responses occurred in opposite phases of the stimulation cycle, they largely cancelled one another when combined, resulting in a markedly reduced modulation in the aggregate population response. In contrast, AM stimulation produced robust oscillatory modulation in both CN and thalamic populations. The aggregate population responses closely followed the stimulation envelope and remained prominent despite the presence of neurons with different preferred phases. Consequently, population level modulation during AM stimulation was substantially stronger than that observed during constant-amplitude AC stimulation.

This difference is also reflected in the PLVs calculated from the combined spike locations of all recorded neurons (Fig. 7C, D). For both CN and thalamic neuron populations, the upward and downward subpopulations exhibited measurable phase locking during AC stimulation, despite being weaker than the responses observed during AM stimulation. However, when the two AC subpopulations were combined, their opposing phases resulted in near-complete cancellation, yielding minimal phase locking in the aggregate response. In contrast, the combined population responses during AM stimulation retained strong phase locking despite including both upward- and downward-responding neurons.

## 5. Discussion

The present study demonstrates that AM stimulation produces substantially stronger low-frequency modulation than conventional AC stimulation in both CN and thalamic neurons (putatively motor) with strongest effect at the envelope frequencies of 20 Hz followed by 8 Hz. This enhancement was also dependent on the carrier frequency, with the strongest effects generally observed using a 200-Hz carrier, and it was influenced by response modality. Furthermore, analyses of aggregate population responses revealed that the advantage of AM stimulation becomes even greater at the network level because modality-dependent cancellation substantially reduces the effectiveness of constant-amplitude AC stimulation. Together, these findings suggest that AM stimulation leverages a cellular mechanism that results in CN cells being entrained by the envelope of the stimulation waveform and gets propagated to the thalamic cells as well.

### 5.1. AC Entrainment and Transition-Evoked Mechanism of AM Modulation

Our previous studies characterized the frequency dependence of PC entrainment during continuous AC stimulation. PC phase locking is weak at low frequencies (≤20 Hz), increases with stimulation frequency and reaches its strongest levels within an intermediate frequency range (100 -200 Hz), before declining again [45]. For continuous AC stimulation, we propose that the correspondence between PC and CN response remains similar across the frequency range. Although this relationship may be further shaped by factors such as the CN cell response modality and differences in the timing of convergent PC inputs, the overall frequency dependence of CN entrainment largely reflects that of the projecting PC population. That is, the weak CN modulation observed at low AC frequencies can be explained primarily by the weak phase locking of the PCs, and the stronger PC entrainment at higher frequencies produces stronger steady-state modulation of CN activity.

On the other hand, transient responses to sharp changes of the stimulation current should be investigated separately[45]. A potential mechanism that can explain the current data is as follows: A fast transition preferentially influences PCs that are close to firing by advancing their spikes into a relatively narrow time window. When the transition is not immediately preceded by another effective transition, a large pool of PCs are available for recruitment in the next transition, allowing many projecting PCs to respond nearly simultaneously. Their convergent inhibitory inputs can then produce a brief but pronounced suppression of CN firing. Consistent with this mechanism, abrupt waveform transitions in the present experiments were followed by a transient decrease in CN spike probability and a small subsequent rebound. The sensitivity of CN neurons to millisecond-scale synchrony of PC inputs is also supported by previous studies [61, 62].

The effectiveness of such a transition is therefore dependent on the immediately preceding stimulation history. Once a strong transition recruits the PCs that were close to firing, those neurons become less likely to be recruited by the following transition if the intrinsic ISI of the PCs is longer than the interval between transitions. This explains why the first effective transition of a constant-amplitude AC burst can produce particularly strong synchronized recruitment, whereas subsequent cycles produce weaker responses as the stimulation approaches a steady-state pattern. Our previous theta AC-burst experiments demonstrated that periodically repeating this initial transition-evoked response can generate low-frequency modulation of CN activity at the burst frequency [45]. The brief transition-evoked CN inhibition can therefore be considered as a building block for generation of low frequency modulation in the CN.

AM stimulation appears to use this building block differently from constant-amplitude AC-burst stimulation. Rather than abruptly introducing the full amplitude at the beginning of each burst, the AM envelope gradually increases the amplitude in successive transitions. A relatively small transition initially recruits PCs that are most susceptible to stimulation. As the envelope rises, subsequent transitions become progressively stronger and can recruit additional PCs that were not recruited by the preceding, smaller transitions. Thus, synchronized PC recruitment is distributed across multiple carrier cycles and across different subsets of the projecting PC population rather than being concentrated predominantly at the first transition. The resulting sequence of temporally distributed inhibitory inputs can combine to produce a broader and smoother suppression of CN firing that follows the low-frequency AM envelope. In this framework, CN neurons do not need to directly detect or decode the envelope. Instead, the low-frequency response is constructed through the inhibitory PC-CN connection: rapid carrier transitions provide the temporal precision required to synchronize subsets of PCs, while the gradual change in transition amplitude distributes their recruitment across the envelope cycle. The PC–CN synaptic convergence thereby transforms a sequence of brief, high-frequency synchronization events into a slower modulation of CN firing probability.

### 5.2. Role of Response Modality in AM Modulation

An important finding of the present study is that modality of the cell response strongly influences the relative effectiveness of AM and AC stimulation. Previous recordings demonstrated that some PCs produce excitatory responses following the positive-going transitions whereas others respond preferentially to the negative-going transitions. These populations were previously referred to as upward and downward PCs [45]. Because CN neurons receive converging inputs from many PCs [62], the relative contributions of upward and downward PCs determine the temporal structure of the downstream response.

A CN neuron receiving inputs predominantly from one type of PCs will exhibit a unimodal response whereas a CN neuron receiving substantial inputs from both upward and downward PC populations will exhibit a bimodal response in their AC-cycle triggered spike histograms. The present results demonstrate that bimodal CN neurons consistently exhibit greater AM enhancement over conventional AC stimulation than unimodal neurons. Interestingly, the superiority of AM resulted mainly because AC modulation was markedly reduced in bimodal neurons, whereas AM modulation remained comparatively independent of response modality. Consequently, superiority of AM stimulation increased with increasing bimodality.

One possible explanation for this dependency of AC modulation at low frequency on response modality comes from the frequency dependence of phase locking in the presynaptic PC populations. As discussed in our previous study (see Suppl. Fig. 4 in [47]), the observed modality of a downstream neuron depends not only on the relative contributions of upward and downward PCs but also on the sharpness of their histograms. When the two PC populations exhibit strong phase locking, their spike probability distributions remain narrow, and two populations separated by approximately 180° produce a clear bimodal response in downstream neurons. As phase locking decreases, however, each distribution becomes broader and the overlap between the upward and downward populations increases. Because our previous results demonstrated that PC phase locking decreases substantially as stimulation frequency approaches the lower end of the spectrum, the phase distributions produced during low-frequency AC stimulation are expected to overlap considerably more than those observed at high frequencies. Consequently, responses originating from mixed upward and downward PC populations undergo greater cancellation of the opposing components, reducing the measurable modulation produced by conventional AC stimulation, while CN neurons receiving inputs predominantly from either upward- or downward-responding PCs would experience less cancellation and therefore be expected to exhibit higher PLVs. In contrast, the envelope-frequency modulation generated by AM stimulation appears to be much less sensitive to this overlap, making AM modulation comparatively robust to the underlying response modality.

### 5.3. Population-Level Consequences of Modality in CN Cells

The effect of response modality can extend beyond its influence on individual CN neurons, and lead to a second level of cancellation at the population level. As discussed above, convergence of upward- and downward-responding PC inputs can reduce the modulation of an individual CN cell, particularly when phase locking is weak. After this synaptic transformation, however, CN and thalamic neurons can themselves exhibit unimodal responses with opposite preferred phases. At low frequencies, most CN (see Fig. 6g in Mourra et al. [46]) and thalamic neurons (see Fig. 5C in Roshani Talesh *et al*.[47]) exhibit unimodal responses, which can be further separated into upward- and downward-responding groups whose preferred phases are approximately 180° apart during conventional AC stimulation. Although neurons in each group can individually exhibit measurable phase locking, combining their activity results in substantial cancellation between the two opposing response phases. Thus, modulation that has already been weakened at the level of individual CN cells can be further reduced, and may become nearly absent, when activity is considered across the neuronal population. Consequently, measurements of phase locking in individual neurons may overestimate the population-level modulation produced by conventional AC stimulation.

AM stimulation overcomes this limitation because the modulation phase at envelope frequency was independent of the response modality of the CN cells at carrier frequency. As a result, responses from different neurons become aligned to a common low-frequency temporal structure, and interestingly the modality of the carrier-frequency response does not determine the phase of the envelope-frequency modulation. That is, the AM stimulation always produces inhibition in the CN and thalamus in-synch with the start of AM envelope with only small delays due to axonal propagations. Consequently, modulation remained prominent after combining neurons into an aggregate population response. Thus, the advantage of AM stimulation over AC becomes even more pronounced at the network level than would be predicted from individual cells alone.

This potential advantage of AM stimulation may extend beyond the low-frequency range examined in the present study. At low levels of AC entrainment, the broad phase distributions associated with opposing response modalities can substantially overlap and cancel at the population level. As entrainment becomes stronger with increasing frequency, however, the phase distributions become narrower, and the same approximately 180° separation between opposing modalities instead produces two distinct peaks within each stimulation cycle, changing the dominant population modulation toward twice the stimulation frequency. Thus, depending on the strength of entrainment, response modality may cause conventional AC stimulation to produce either weak population modulation due to cancellations or a dominant population oscillation at a frequency twice the applied stimulation frequency. By contrast, because the phase and frequency of AM-induced modulation are determined primarily by the envelope rather than by the modality of the carrier response, AM stimulation may provide more predictable control over both the frequency and phase of modulation in population activity. This possibility motivates extending AM stimulation to envelope frequencies above the 20 Hz range examined here.

### 5.4. Propagation of AM Responses to the Motor Thalamus

The modulation observed in motor thalamic neurons closely mirrored the properties of CN responses. Similar envelope frequency dependence and carrier-frequency dependence were observed in both structures. These findings support the hypothesis that AM-generated modulation originates within the cerebellar cortical–nuclear circuit and is subsequently transmitted through cerebello-thalamic pathway. The exact mechanism of how this transmission occurs depends on the convergence and divergence patterns from CN outputs to the thalamic cells. Nonetheless, the simplest interpretation is that firing probabilities of thalamic cells are strongly shaped by that of the CN cells through their excitatory projections.

### 5.5. AM-tACS May Differ from Temporal Interference (TI) in Mechanism

Temporal interference (TI) uses two or more high-frequency electric fields with slightly different frequencies whose superposition produces an amplitude-modulated field in the target region that rotates in space at the frequency of the difference. The AM-tACS waveform of the present study is similar to the amplitude-modulated electric field generated in TI, although the field does not rotate. For this electric field to influence neuronal activity at the difference frequency, there must be a mechanism by which neural circuits track the envelope of the high-frequency interference waveform. Whether the cellular or network mechanisms [63] are responsible for the envelope sensitivity of TI remains under investigation. The mechanism proposed for cerebellar AM-tACS here emerges as a property of the synaptic connections in the cerebellar circuit. The reported modulatory effect of TI, however, is probably not utilizing this synaptic mechanism because the envelope modulation of AM-tACS at the kilohertz frequencies of carrier was much reduced in our test trials (not shown).

TI is implemented using carriers in the kilohertz range to minimize direct neural responses to individual carrier fields. In contrast, the proposed cerebellar AM mechanism depends on the carrier being sufficiently effective at influencing PC spike timing. Accordingly, increasing carrier frequency should eventually reduce, rather than enhance, the effectiveness of this mechanism as neuronal responsiveness to individual carrier cycles declines. The present finding, that AM stimulation was effective with 200 Hz carrier and increasing the carrier frequency to 400 Hz eliminated the advantage over conventional AC stimulation, is consistent with this prediction. Therefore, although AM-tACS and TI both involve amplitude-modulated AC electric fields, the synaptic mechanism proposed here may not be the underlying mechanisms of TI.

TI attempts to achieve spatial selectivity through the interaction of electric fields generated by multiple stimulation sources, while substantially high electric fields remain present along the paths between the electrodes and the target. The advantage of the mechanism proposed here is that the applied electric field only needs to engage the cortical neurons near the surface that are excitable with low stimulation currents. Low-frequency modulation can then be generated and propagated to deeper structures through the existing anatomical pathways. Consistent with this interpretation, envelope-frequency modulation generated in the cerebellar output was also observed in motor thalamic neurons. Thus, modulation of a deep target does not necessarily require generation of a strong electric field at the target itself.

### 5.6. Practical Advantages of AM Stimulation

Beyond producing stronger modulation at both the cellular and population levels, AM stimulation possesses several practical advantages over conventional low-frequency AC stimulation. Because the response is organized by the envelope cycle, the phase of the modulation remains relatively predictable despite the presence of upward and downward response modalities. This predictability may facilitate strategies aimed at either enhancing or suppressing ongoing neural oscillations through constructive or destructive interference.

AM stimulation enables low-frequency modulation while employing relatively high carrier frequencies. Theoretically, the envelope frequency does not appear in the frequency spectrum of the signal, although the non-linear properties of stimulation electronics [64] and perhaps that of the electrode-tissue interface may violate this assumption. However, if it can be achieved, the lack of frequency components at the envelope frequency is extremely useful for separating the modulated local field potentials from the stimulation artifacts in neural recordings with implanted or scalp electrodes using simple linear filtering. Furthermore, from an engineering perspective, higher frequencies reduce charge injection density at the electrode–tissue interface by one to two orders of magnitude and allow the use of smaller stimulating electrodes for the same stimulation current. Smaller scalp electrodes, in turn, would provide more localized stimulation of the underlying cortex and high-definition electrode configurations [65]. In summary, AM stimulation may offer a practical means of generating artifact-free low-frequency neural modulation while retaining many of the technical advantages associated with high-frequency stimulation.

### 5.7. Conclusions

The present results demonstrate several advantages of AM stimulation waveform over pure sinusoidal stimulation specifically for modulation of the cells in the cerebello-thalamic pathway at low frequencies. There are both neuromodulatory and technical advantages that warrant further testing in unanesthetized subjects potentially with greater functional benefits than standard AC stimulation. These results may also generalize to other multi-synaptic pathways in the brain where the basic mechanism of neuromodulation leveraged by the AM stimulation applies.

