## Supplementary Figures 1-5 for "Amplitude-Modulated AC Stimulation Enhances Entrainment at the Envelope Frequency in Cerebellar Nuclear and Motor Thalamic Neurons"

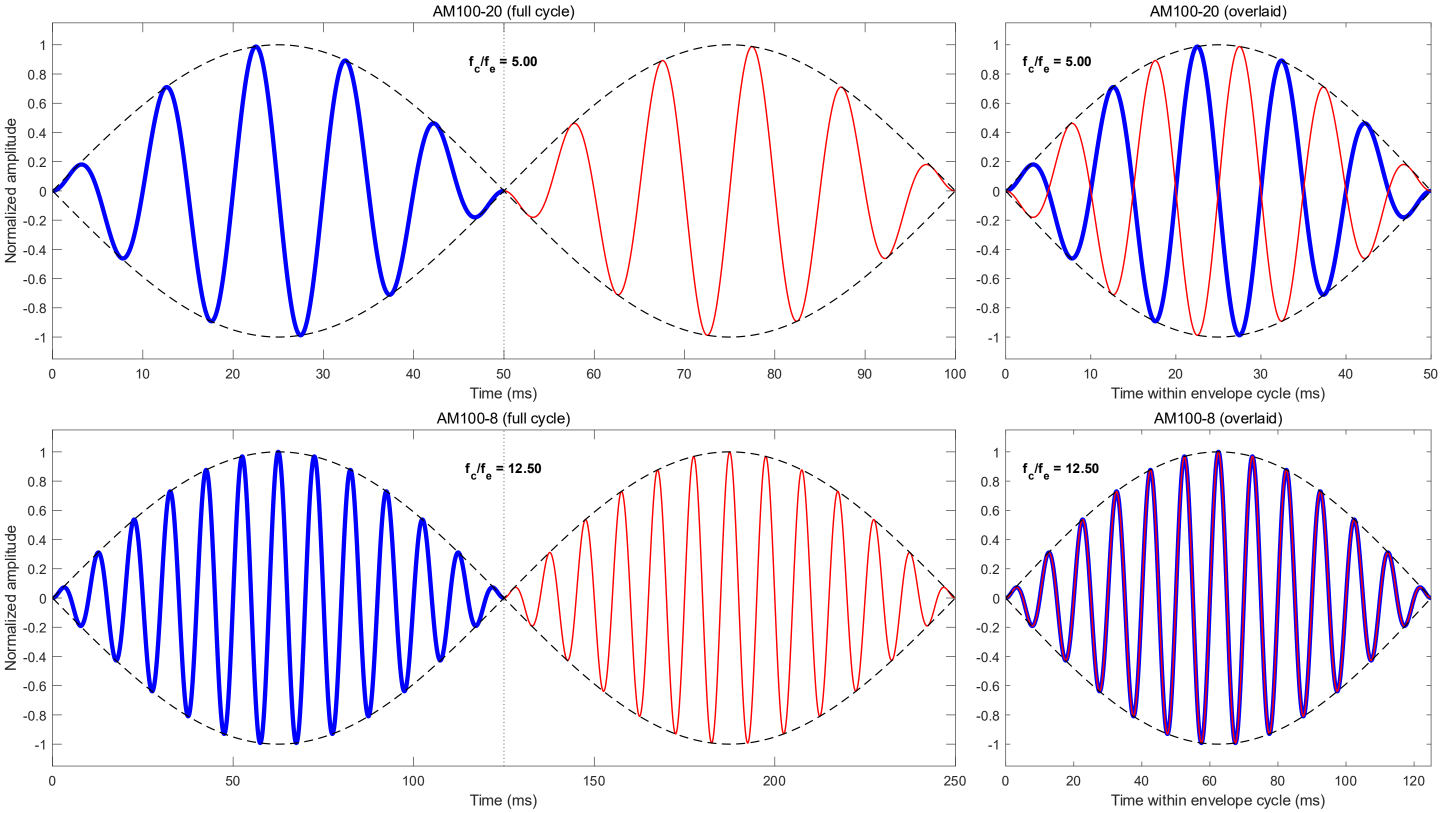


**Supplementary Fig. 1. Phase relationship between consecutive AM cycles.** The left panels show one complete cycle of the AM waveform for AM100-20 (top) and AM100-8 (bottom). Blue and red traces represent the stimulation waveform during the positive and negative half-cycles of the sinusoidal modulation signal, respectively, which has a frequency of $f_e/2$. Black dashed lines indicate the amplitude envelope. The right panels show the positive and negative half-cycles overlaid, which are sequentially repeated at the frequency of the AM envelope ($f_e$) in the AM signal. For AM100-20 ($f_c/f_e = 5$), the AM waveform has opposite phases in consecutive cycles (top right), whereas for AM100-8 ($f_c/f_e = 12.5$, non-integer), it has overlapping phases (bottom right). These examples illustrate how the phase relationship between consecutive AM envelope cycles depends on the carrier-to-envelope frequency ratio. Because PLV during AM stimulation was calculated relative to the envelope period ($1/f_e$), the AM waveform may or may not be switching phases in consecutive cycles depending on the ratio $f_c/f_e$ being an integer or not.

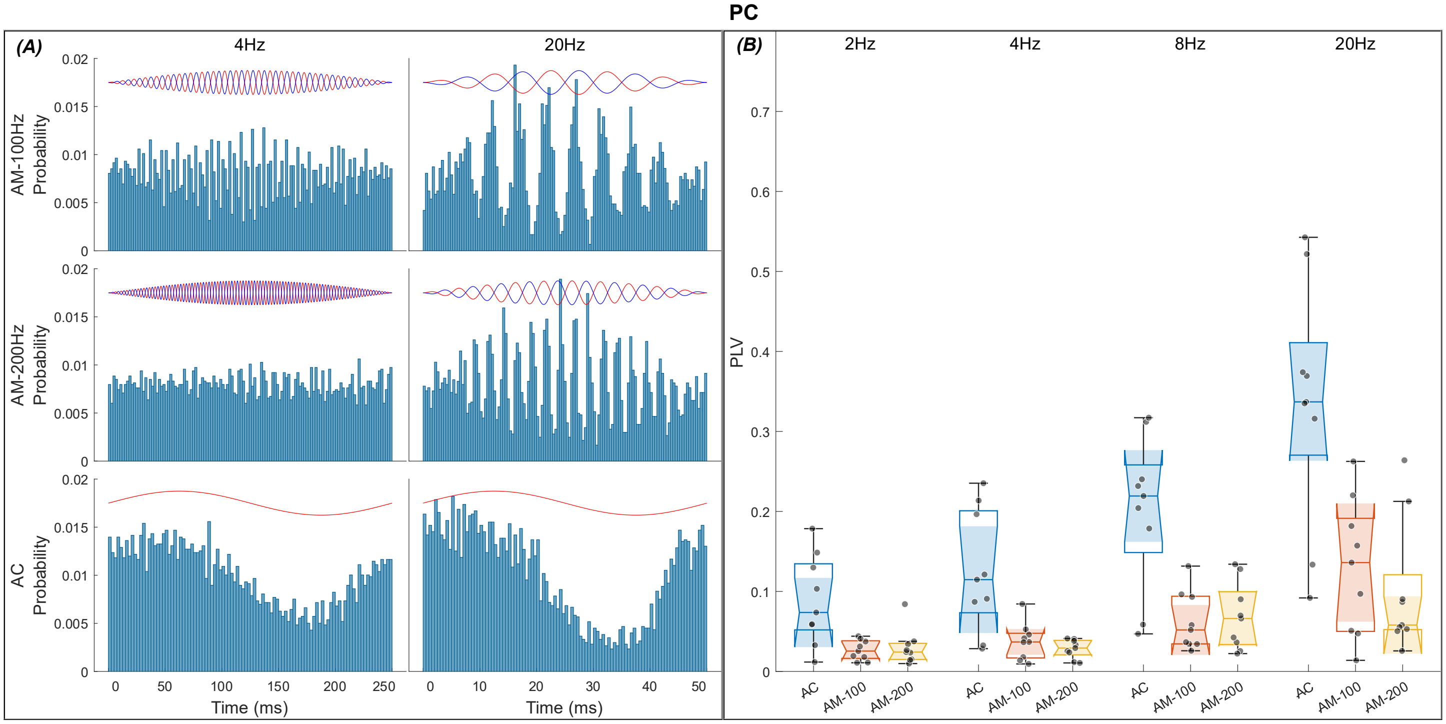



**Supplementary Fig. 2. Purkinje cell responses during AC and AM stimulation.** ***(A)*** Representative probability histograms triggered by the stimulation cycle from a PC during AM-100, AM-200, and constant-amplitude AC stimulation at envelope frequencies of 4 Hz and 20 Hz (red/blue traces). During AM stimulation, the PC exhibited strong modulation at the carrier frequency, while modulation at the envelope frequency was weaker. ***(B)*** PLVs calculated at the stimulation frequency for AC and at the envelope frequencies of 2, 4, 8, and 20 Hz for AM. Data were obtained from 9 PCs recorded in three rats (cerebellar vermis, lobule VIb).

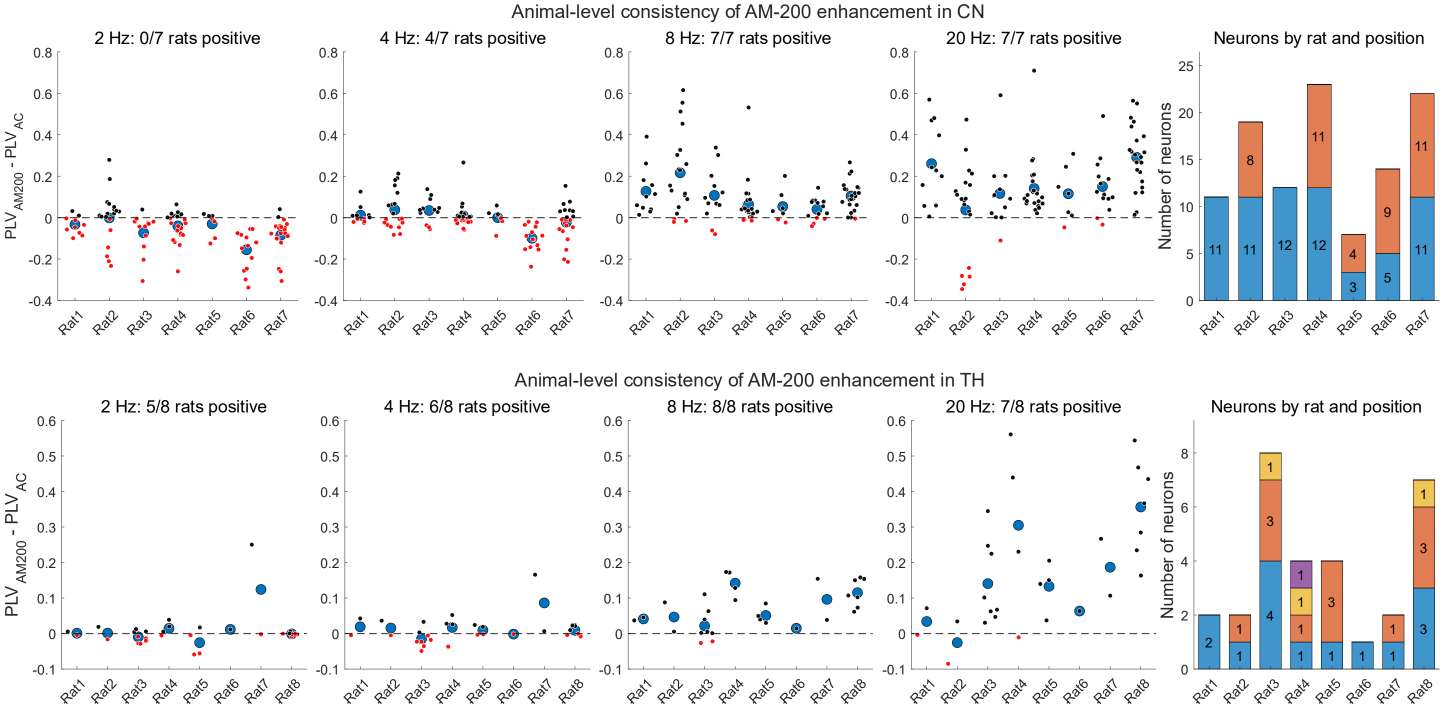



**Supplementary Fig. 3. Animal-level consistency of AM-200 enhancement in cerebellar nuclear and motor thalamic neurons.** ***Top*:** Paired differences in PLV between AM-200 and conventional AC stimulation at 2, 4, 8, and 20 Hz for cerebellar nuclear (CN) neurons (108 neurons from 7 rats). ***Bottom*:** Same analysis for motor thalamic (TH) neurons (30 neurons from 8 rats). Individual neurons are represented by black (positive differences) or red (negative differences) points, whereas blue circles indicate the mean PLV difference for each animal. Positive values indicate stronger phase locking during AM-200 stimulation. The number of animals with positive mean differences is shown above each panel. The stacked bar charts on the right show the number of neurons isolated at each recording position (marked by different colors) within the targeted site (CN or TH) in a given animal.

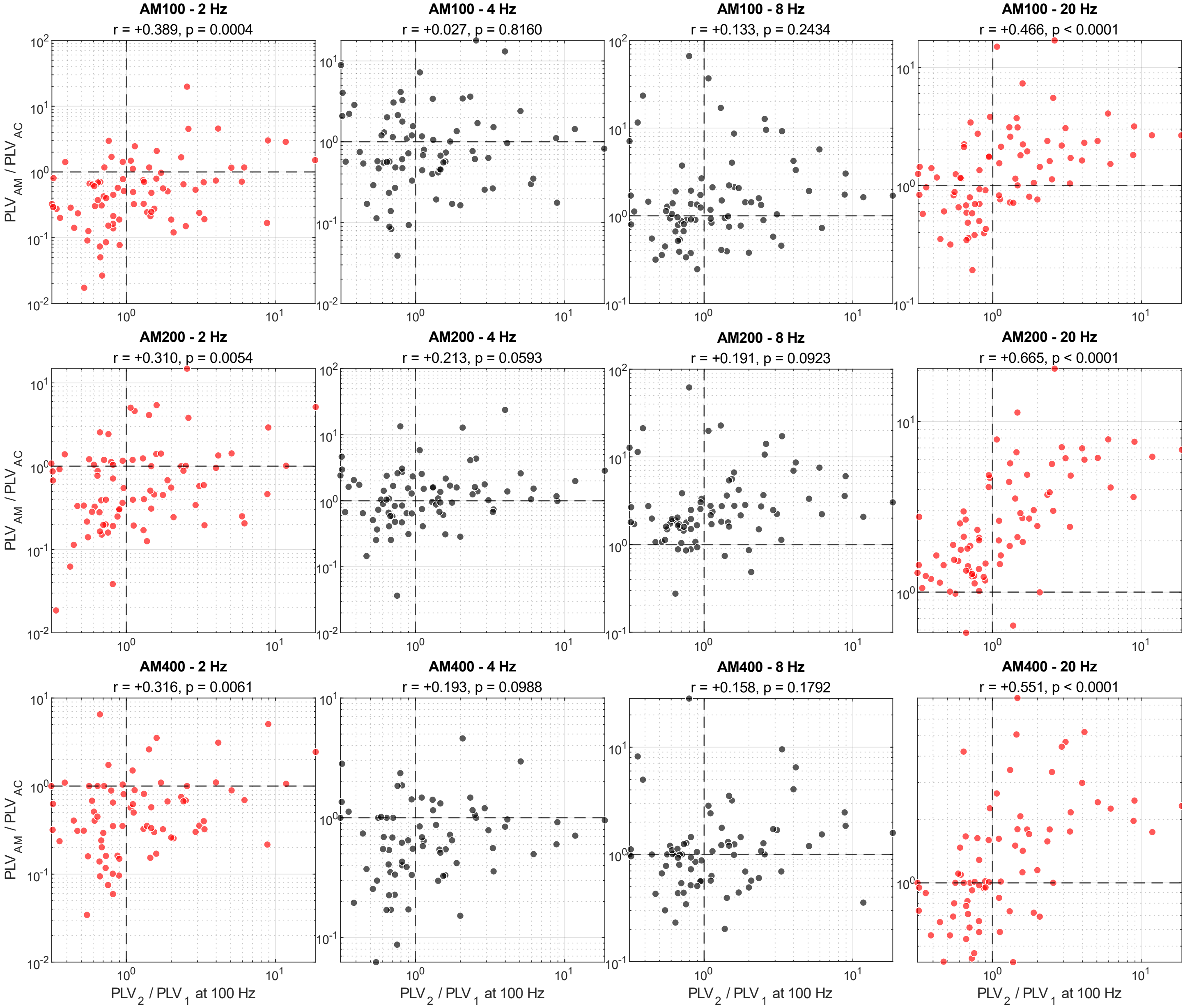



**Supplementary Fig. 4. Relationship between response modality and the relative effectiveness of AM stimulation across carrier and envelope frequencies in CN cells.** Scatter plots show the relationship between response modality, quantified as PLV2/PLV1 during 100-Hz AC stimulation, and the relative effectiveness of AM stimulation compared with AC, quantified as PLV(AM)/PLV(AC). Rows correspond to AM carrier frequencies of 100, 200, and 400 Hz, and columns correspond to envelope frequencies of 2, 4, 8, and 20 Hz. Each point represents one neuron under the indicated stimulation condition. Pearson's correlation coefficients (r) and corresponding p-values were calculated using $log(PLV2/PLV1)$ and $log(PLV(AM)/PLV(AC))$ and are indicated above each subplot. Dashed vertical and horizontal lines indicate a ratio of 1. Subplots with significant correlations ($p < 0.05$) are marked as red dots, whereas non-significant conditions are shown in gray.

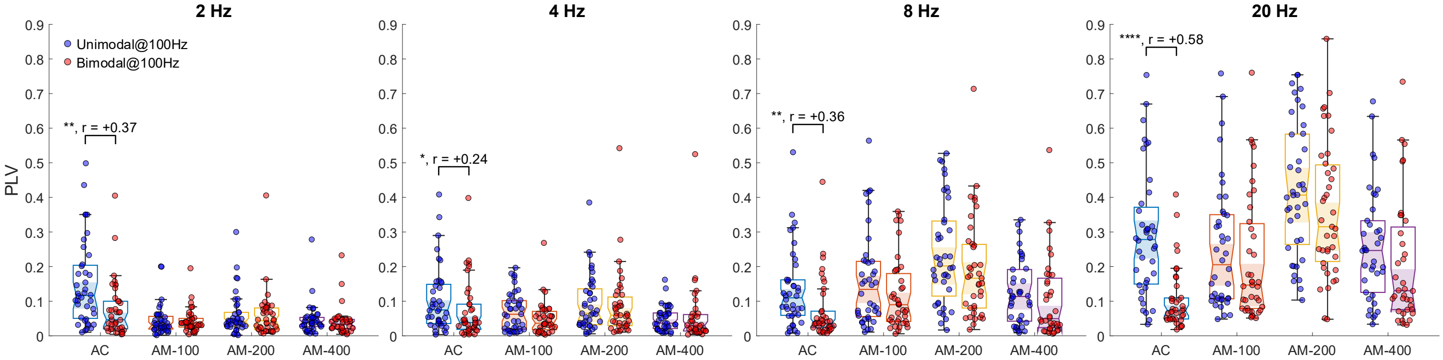


**Supplementary Fig. 5. Effect of response modality on PLV during conventional AC and AM stimulation across modulation frequencies.** PLVs measured in CN neurons during conventional AC stimulation and AM stimulation with carrier frequencies of 100, 200, and 400 Hz at envelope or AC frequencies of 2, 4, 8, and 20 Hz. Neurons were classified as unimodal (PLV1 > PLV2, blue) or bimodal (PLV2 > PLV1, red) according to their responses during 100-Hz AC stimulation. Individual neurons are represented by points, and boxplots show the distribution of PLVs within each group. Comparisons between unimodal and bimodal groups were performed using two-sided Wilcoxon rank-sum tests, with effect sizes reported as $r = Z/\sqrt{N}$. Only significant differences are indicated ($*p < 0.05$, $**p < 0.01$, $***p < 0.001$, $****p < 0.0001$). Unimodal neurons exhibited significantly greater PLVs than bimodal neurons during conventional AC stimulation at all four frequencies (uncorrected $p < 0.05$), whereas no significant differences between the groups were observed during AM stimulation.
